# Evidence of splicing errors during fly ageing using long-read transcriptomes

**DOI:** 10.64898/2026.12.19.775492

**Authors:** Dan J. Hayman, Gracie Adams, Mirre J. P. Simons

**Affiliations:** School of Biosciences, University of Sheffield, Western Bank, S10 2TN, Sheffield

## Abstract

The processing of RNA in different isoforms (splicing) and errors therein have been associated with disease, ageing and anti-ageing treatments. Advances in long-read sequencing (e.g. Oxford Nanopore) now allow full transcript length measurement that from a technical standpoint should outcompete short-read sequencing platforms (e.g. Illumina) when studying RNA splicing. However, most studies assessing the transcriptome with age have used short-read sequencing platforms. Here, we report the first observational study using long-read transcriptome sequencing of ageing in female flies on dietary restricted (DR) and full diets. Our data confirm that splicing fidelity reduces with age. Surprisingly, DR, even though it extended lifespan, seems to also reduce splicing fidelity. We further find that certain classes of splicing events occur more frequently than by chance. Furthermore, RNA splicing itself is enriched in the genes that are differentially spliced during ageing on DR. Finally, most specific splicing changes appear highly context-specific with effects siloed in diets and at different ages. This observation fits with recent studies of the ageing transcriptome in mice and non-human primates and suggests that ageing may lead to the appearance of transcriptional signatures in splicing that are context-specific to start with. We suggest that studying the transcriptomic response of the few known manipulations of spliceosome components that are pro-longevity may reveal shared core mechanisms that can ultimately be targeted to achieve an extended human healthspan.

## Introduction

Molecular dysregulation is at the heart of ageing (Gladyshev 2026; Simons & Tatar 2026). Within the central dogma the connection between gene and protein has an intermediate layer that is highly variable, different RNAs from the same gene, and this complexity is still becoming increasingly recognised. During ageing splicing becomes dysregulated (Schmauck-Medina et al. 2022). Indeed, treatments that are prolongevity such as DR and mTOR suppression cause changes in splicing and spliceosome expression (Hayman & Simons 2026; Rhoads et al. 2018) and these changes may even be required for their lifespan extension (Heintz et al. 2017).

Characterising splicing changes with ageing is not straightforward and dependent on the method. Several studies have used single locus reporters that allow the *in vivo* tracking of splicing efficiency at a single experimental transgenic site (García-Alcover et al. 2014; Heintz et al. 2017). Other studies have used whole transcriptome approaches to track splicing with age. A challenge with such methods is that short-read sequencing from a technical sense is less able to distinguish different splicing events precisely, as reads covering both sides of the event are required. These limitations are present when splicing events are evaluated bioinformatically, but also at the step where a transcriptome is built or annotated to compare the measured transcriptome against.

Several short-read studies have shown, however, that splicing changes with ageing. For example, in flies (*Drosophila melanogaster*), showing increased intron retention in the head with age (Adusumalli et al. 2019). This pattern seems to hold across species, ranging from *C. elegans* to humans (Lee et al. 2024). A recent study in mice and humans showed that splicing degenerates with age, and an ageing “clock” - a statistical model predicting age - can be built using such data on splicing (Zhang et al. 2026). A study in mice on the haematopoietic system using a combination of short- and long-read sequencing found evidence for increased intron retention with ageing but no evidence for differential isoform usage (Mincarelli et al. 2023).

Long-read sequencing when combined with short-read sequencing often agrees, but returns fewer splicing events, perhaps suggesting lower statistical power or equally plausible higher precision reducing false positives (Koopmans et al. 2026). This pattern may be more general even though the number of studies of splicing changes with age using long-read platforms is substantially smaller. Reported splicing changes appear less dramatic than when identified using short-read (Illumina) platforms, in e.g. *C. elegans* (Schiksnis et al. 2024), mouse brain (Kumar et al. 2024) and non-human primate hippocampus (Harper-Alexander et al. 2026). In particular, intron retention, a feature commonly associated with disease and ageing (Porras-Tobias et al. 2025), has been suggested to be unreliably detected with short-read sequencing (David et al. 2022). With long-read sequencing read depth is often lower as costs per read are higher, reducing power to detect differential splicing. Finally, complex genomic regions with overlapping genes may hamper the separation of gene-specific from isoform specific effects.

The fruit fly (*Drosophila melanogaster*) has a relatively simple transcriptome with, in comparison to mammals, a smaller isoform repertoire (Brown et al. 2014). Short-read sequencing (and microarray) studies in flies were amongst the first to study transcriptional change with age (Pletcher et al. 2002) and to subsequently establish intron retention during ageing (Adusumalli et al. 2019). Splicing itself appears central to ageing in the fly and we recently showed that manipulations of individual components of the spliceosome modulate lifespan (Hayman & Simons 2026). However, prior studies of the fly transcriptome during ageing have not used long-read sequencing. Here, we studied transcriptomic changes in female flies on fully fed and DR diets during ageing using long-read cDNA sequencing.

## Results

### Splicing events increase with ageing

Transcripts including different levels of missplicing events were assigned using DRIMSeq and DEXseq (Nowicka & Robinson 2016; Anders et al. 2012), based on a previously described workflow (Love et al. 2018). By comparing the structural changes each splicing event produces at a transcript level (Lawrence et al. 2013), alternative splicing which is likely adaptive (i.e. differential merging of exons to generate viable isoforms) can be separated from events that are most likely maladaptive, such as intron retention. Long-read sequencing compared to short-read sequencing, from a technical perspective, should aid separating these events as often the full transcript is measured.

Ageing increased the incidence of splicing events under both dietary restriction (DR, Figure 1C,D) and fully fed (“Rich”) conditions (Figure 1B). The oldest flies we included were on DR (Figure 1E) and compared to young flies on DR, this time point shows no clear upregulation of splicing events. However, this is the DR comparison in which the largest number of genes show differential transcript use (DTU; adjusted p-value < 0.0001, Fisher Exact Test with Benjamini-Hochberg correction, comparing genes changed in all DR comparisons). A tentative conclusion from this could be that splicing gets severely dysregulated at the oldest ages and hence overall heterogeneity surpasses directional effects. The absolute number of transcripts annotated as having splicing events was still relatively small, however, suggesting that errors in splicing, although detectable, may be less prevalent or pronounced than previously thought or may require deeper sequencing. Interestingly, when we separate out the location of the splicing as terminal (choice of 5’ transcription start site or 3’UTR termination site) and internal events (internal splice site choice, exon skipping or intron retention), effects do not appear to localise strongly (Figure 1B,C,D,E).

**Figure 1.**
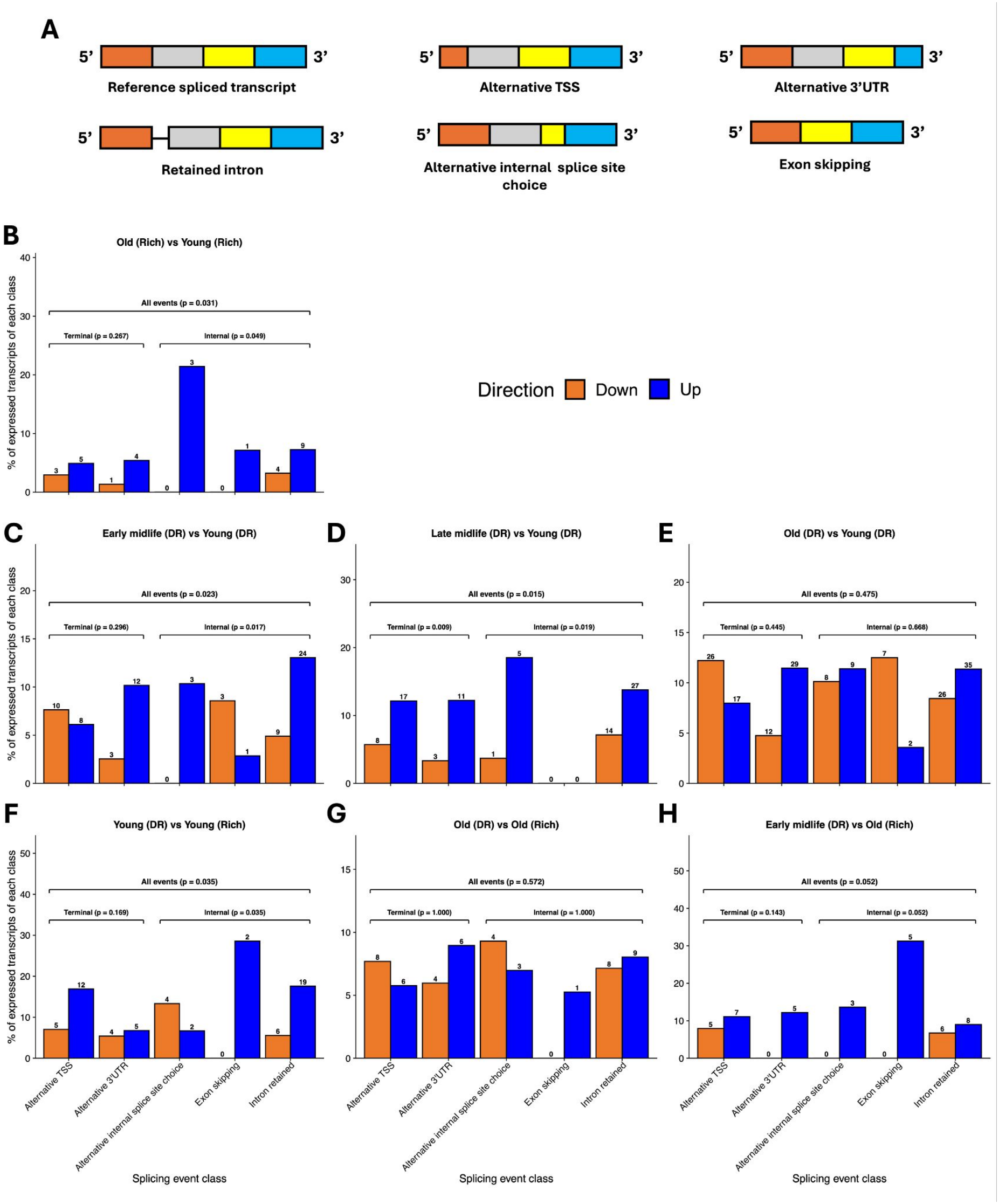
Ageing and DR increase splicing events except in the oldest flies. **(A)** Alternative transcripts can be produced by structurally distinct splicing events. We categorised significant DTUs (stageR transcript-level FDR < 0.05) into each of these splicing event classes, and whether they shifted up or down, to assess the splicing event landscape across 7 comparisons with regard to ageing and dietary conditions (Rich or DR diet): (**B**) Old vs Young (both Rich), (**C**) Early midlife vs Young (both DR), (**D**) Late midlife vs Young (both DR), (**E**) Old vs Young (both DR), (**F**) Young (DR) vs Young (Rich), (**G**) Old (DR) vs Old (Rich), and (**H**) Early midlife (DR) vs Old (Rich). All Young samples were collected at 98% survival, whereas Old samples were collected at 15% survival. Early midlife and Late midlife were each collected only in DR conditions, at 70% and 38% survival, respectively. Early midlife samples were collected close in chronological time to the Old Rich samples, hence why we compare these in **H**. P-values from two-sided exact binomial tests are shown, comparing the proportion of transcripts significantly shifting up vs down overall (top bracket), or split into terminal and internal event classes (bottom brackets), against a null expectation of equal directional split. This was tested using raw transcript numbers in each comparison, but in order to visually compare plots between comparisons, y-axes illustrate the number of significant DTUs as a percentage of total expressed alternative transcripts which contain each splicing event class. Raw numbers of significant DTUs are shown on top of each bar.

Perhaps unexpectedly for a treatment that extends lifespan (Supplementary Figure S1), young flies on DR showed a similar increase in missplicing events compared to ageing (Figure 1F,H). Also similar to the ageing effect; when the DR effect was investigated in the oldest flies included (Figure 1G), there was no clear increase in splicing events detected. Perhaps, there is a similar level of dysregulation, however, the absolute number of transcripts was smaller than when we tested the ageing effect (Figure 1E). As a sensitivity analysis we excluded all transcripts that have multiple events, to ensure statistical independence of each event. When we do this there are few transcripts left, but these also in general show increasing dysregulated splicing with ageing (Supplementary Figure S2).

### Few genes are consistently differentially spliced across different ageing time points

We next sought to investigate if a particular group of genes are sensitive to splicing misregulation with age and with DR. Firstly, transcripts that showed splicing with age were not the same for DR and Rich conditions (Figure 2A). Thus splicing events that change during ageing depend on dietary context. Across the age series conducted in DR conditions only, there was a small but statistically significant level of overlap (Figure 2B), suggesting that there is a small core set of transcripts that change with age, with a substantial level of heterogeneity. Across the DR ageing comparisons, 5 transcripts were consistently downregulated and 3 were consistently upregulated; FBtr0088494 (*CG1648*), FBtr0310068 (*cindr*) and FBtr0074176 (*sun*) were upregulated across all DR comparisons, while FBtr0111163 (*CG40045*), FBtr0084457 (*Lsd-1*), FBtr0299696 (*Mlp60A*), FBtr0070041 (*ND-*

**Figure 2.**
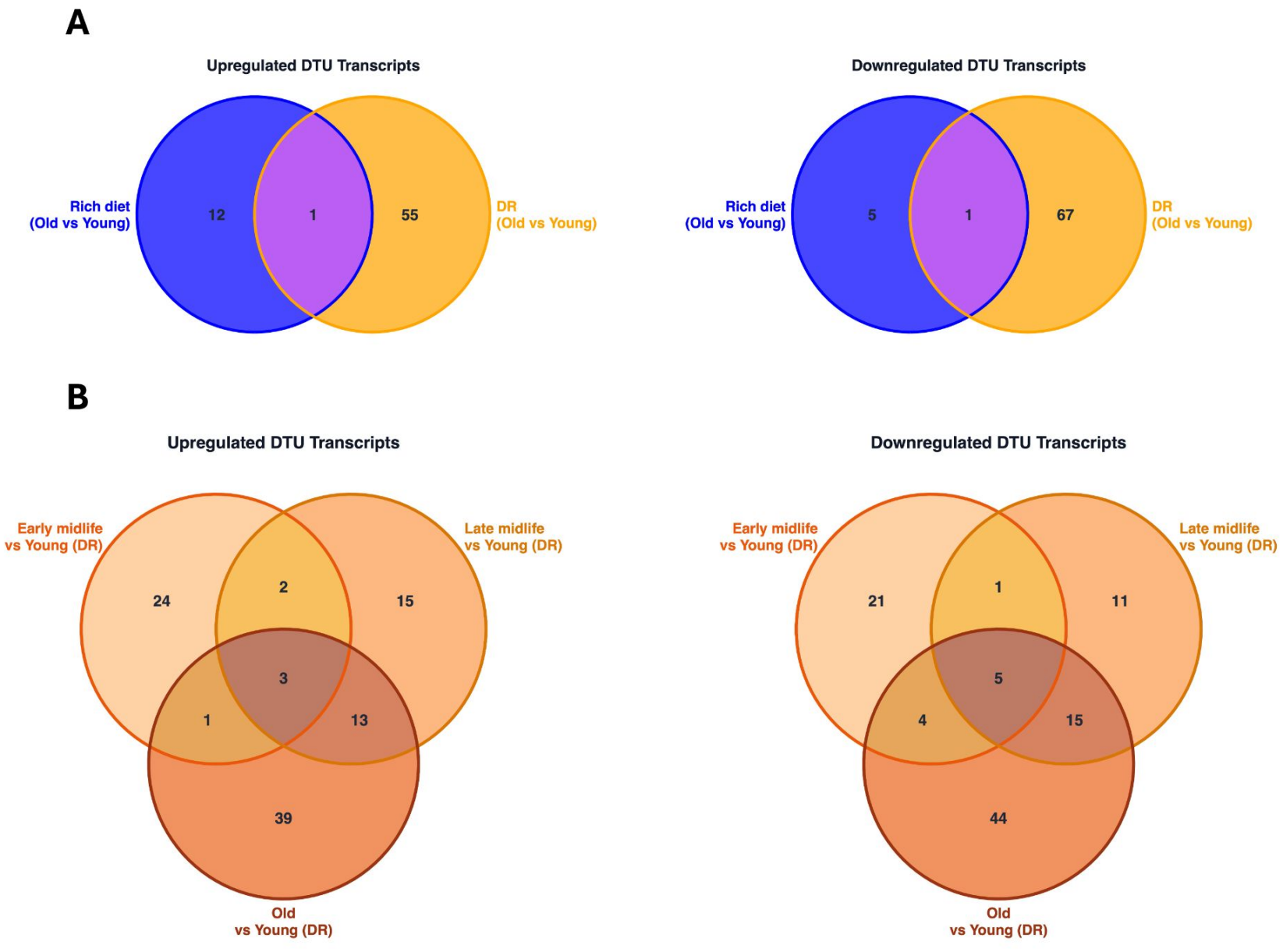
There is limited overlap of significantly differentially used transcripts (DTUs) (adjusted p-value < 0.05) between ageing and dietary comparisons. Few of the same transcripts are found for Old vs Young comparisons between dietary conditions (**A**, Fisher’s Exact Test p-values for each of upregulation and downregulation > 0.05). The single overlapping transcript for both directionalities is *sun* (FBtr0074176 is upregulated and FBtr0074177 is downregulated). There is a statistically significant overlap during ageing on DR (**B**, Exact 3-set Hypergeometric Test p-values for each of upregulation and downregulation < 0.0001), although still more transcripts differ between comparisons than are shared among them. The 3 upregulated transcripts (and genes they originate from) shared between all conditions in **B** are FBtr0088494 (*CG1648*), FBtr0310068 (*cindr*) and FBtr0074176 (*sun*), while the 5 shared downregulated transcripts are FBtr0111163 (*CG40045*), FBtr0084457 (*Lsd-1*), FBtr0299696 (*Mlp60A*), FBtr0070041 (*ND-MLRQ*) and FBtr0074177 (*sun*). Notably, the same *sun* transcripts are shifted in the same directionalities upon ageing in both Rich and DR conditions.

*MLRQ*) and FBtr0074177 (*sun*) were consistently downregulated. Notably, *sun* transcripts are present in both the consistently upregulated and consistently downregulated sets (indicative of a true isoform switch occurring with age). *sun* is an agonist of the G protein-coupled receptor-encoding gene *mth*, mutants of which extend lifespan in flies (Cvejic et al. 2004; Lin et al. 1998). In fact, the same transcripts from *sun* are shifted in the same directionality in both DR and Rich conditions, which represents the only overlapping transcripts (Figure 2B). Consistent differential transcript usage (DTU) of *cindr* is also intriguing from an ageing perspective, as previous work has linked reduction in *cindr* levels to reduced lifespan, and the human orthologue is *CD2AP*, which is a gene associated with risk of Alzheimer’s Disease (Ojelade et al. 2019). Aside from this small shared core of transcripts, the observed heterogeneity between comparisons may be due to context specific effects, namely DR or ageing may cause age-specific disruption in RNA processing machinery. Alternatively ageing, and perhaps DR as well, may increase between-individual heterogeneity that in turn swamps any population level effects.

We tested for Gene Ontology (GO) enrichment for the ageing signature within DR only (genes with significant DTU in any of the DR ageing comparisons) as this dietary condition showed the strongest and most concordant signal. When tested against the background of all genes tested for DTU in any of the DR ageing comparisons, whilst there was significant enrichment, the top categories contained few genes with significant DTUs in them (Supplementary Figure S3). Of particular interest is the enriched term “regulation of alternative mRNA splicing, via spliceosome”. Five genes, namely *Doa*, *Rm62*, *hfp*, *mod* and *ps*, had significant transcript shifts, of the 34 total genes in this category tested. *Rm62* is considered a core spliceosome component in *Drosophila*, although its human orthologues (*DDX5*/*DDX17*) are more frequently considered as spliceosome-associated (Hegele et al. 2012; Park et al. 2004). The other genes in this enriched term are all considered non-core components of the spliceosome. *hfp* (*PUF60*) regulates alternative splicing site choice and *Drosophila* mutants of *hfp* show severe defects during oogenesis (Van Buskirk & Schüpbach 2002). *Doa* (*CLK2*) encodes a kinase that phosphorylates Serine/Arginine-rich (SR) proteins (Araki et al. 2015), including *Rbp1* (Du et al. 1998), an SR protein which we previously found extended lifespan when suppressed (Hayman & Simons 2026). *mod* (*NUCLEOLIN*) is required for transposon silencing (Parikh et al. 2025; Parra & Johnston 2024), while the *Nova1* gene in mice, orthologous to *Drosophila ps*, is required for neuron-specific splicing (Jensen et al. 2000). The spliceosome itself is subject to strong regulatory feedback spread across a network (Rogalska et al. 2024). In addition, certain key spliceosome components involved in early spliceosome assembly have internal autoregulation through nonsense mediated decay via the poison exons they harbour (Leclair et al. 2020). Our results could be interpreted as splicing fidelity being lost with age and subsequently feeding back to affect the isoform choice of genes related to the spliceosome itself.

### Splicing event incidence is not dependent on differential gene expression, but different splicing event classes are not independent from one another

On the individual transcript level we could expect genes that increase in expression in response to either DR or ageing to be more sensitive to missplicing. To test this idea directly we tested for both DR and ageing whether the 10% most upregulated or downregulated genes showed concordant effects in terms of differential transcript usage (DTU). There was no overlap between gene expression change and differential transcript usage, suggesting these effects are technically and perhaps also biologically independent (Figure 3).

**Figure 3.**
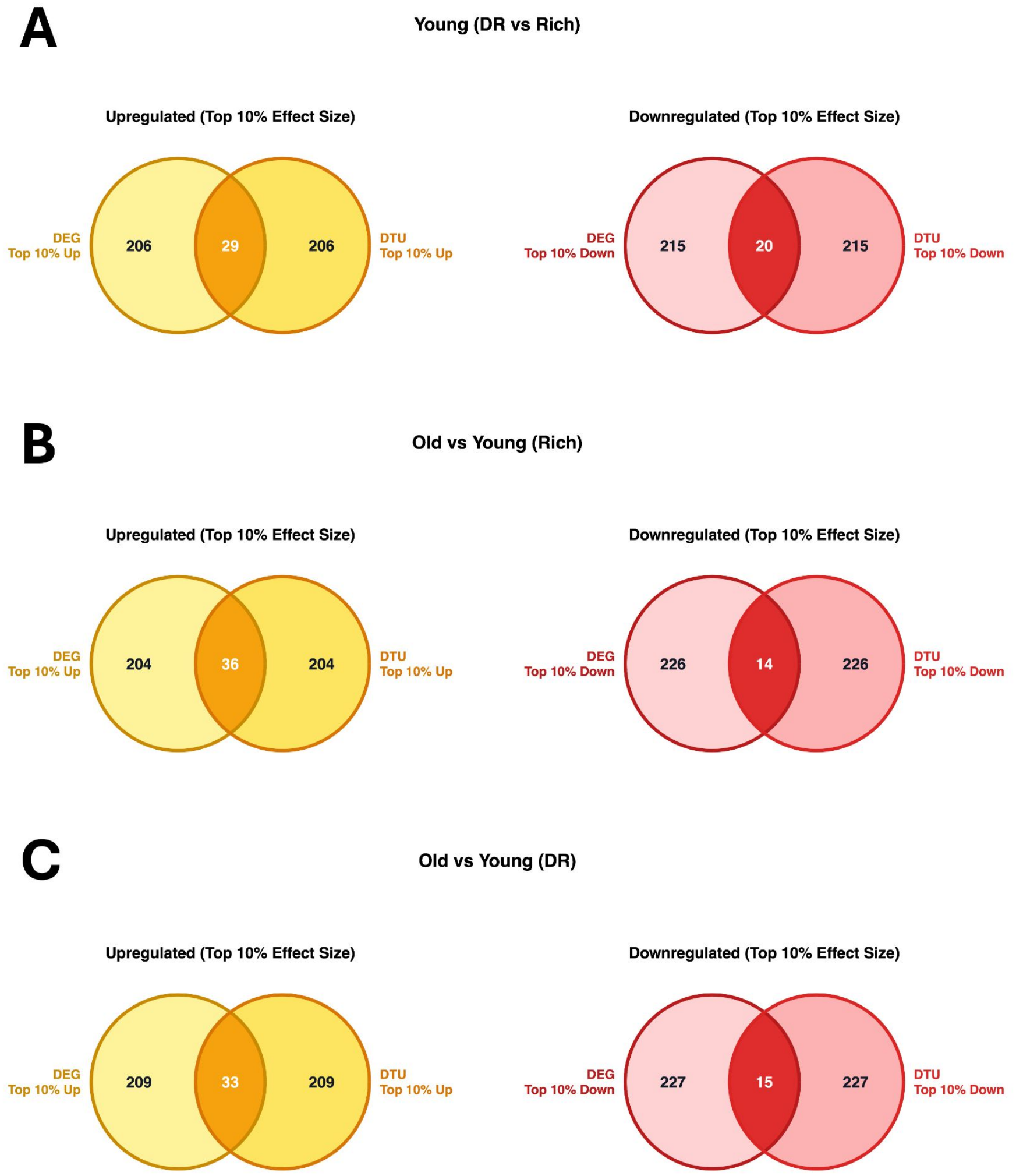
Differential gene expression does not explain which genes are differentially spliced. There is limited overlap between top 10% most upregulated and downregulated genes (from differential gene expression (DEG) analysis) with the top 10% strongest differential transcript usage (DTU) analysis shifts in each direction. (**A**) DR vs Rich diet (both Young), (**B**) Old vs Young (both in the context of a Rich diet) and (**C**) Old vs Young (both in the context of a DR diet). Two-sided Fisher’s Exact Tests with Benjamini-Hochberg multiple-testing correction show no significant overlap between DEG and DTU analysis in any of the comparisons (adjusted p-values > 0.05).

Some transcripts include multiple splicing events, for example, simultaneously harbouring alternative internal splice sites and an alternative transcription start site (TSS). Interestingly, in the full dataset some events co-occured more frequently than expected by chance (Table 1 and Figure 4). Perhaps, most notably, alternative transcripts containing exon skipping in our data are never identified in the absence of terminal events (i.e. alternative TSS or alternative 3’UTR), and are found statistically significantly more frequently than expected in transcripts also containing alternative TSS or both alternative TSS and an alternative 3’UTR. Conversely, alternative internal splice site choice is found significantly more frequently than expected in the absence of any terminal splicing events, and significantly less frequently than expected in transcripts also containing alternative TSS or both alternative TSS and an alternative 3’UTR. Considering that both effects observed here seem to lack independence from alternative TSS, but not from alternative 3’UTR choice, it is tempting to suggest more generally that mechanisms may exist which specifically link alternative TSS occurrence to incidence of internal splicing events, which we currently lack understanding of.

**Figure 4.**
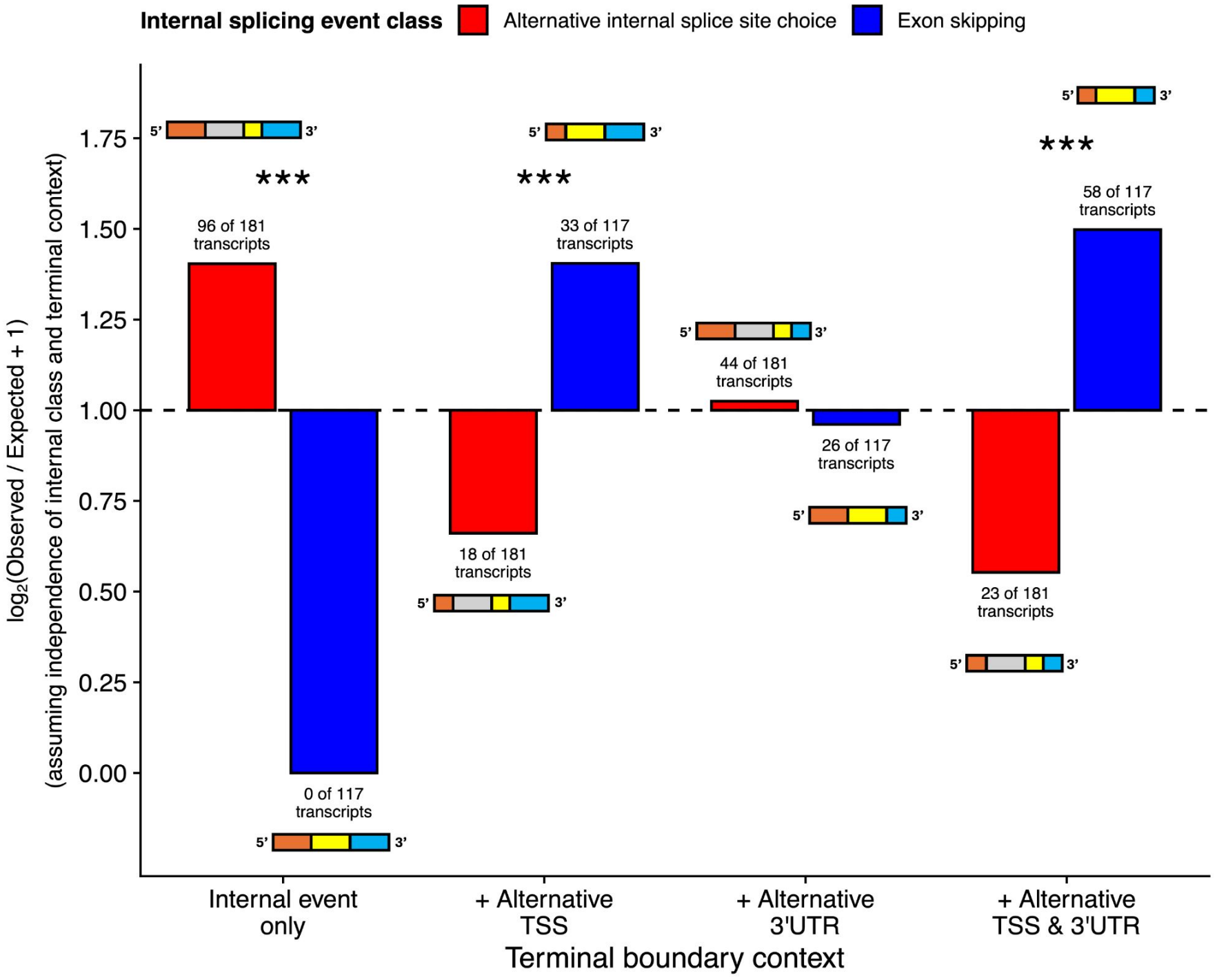
Incidence of internal splicing events are not independent from their terminal splicing context. Two-sided 2x2 Fisher’s Exact Tests were used to test the terminal vs internal splicing context of all transcripts identified across all tested comparisons. Statistics for this are shown in Table 1. Alternative transcription start site (TSS) and alternative 3’UTR choice (terminal splicing events) are able to both be detected in the same transcript using our methodology, whereas alternative internal splice site choice and exon skipping are mutually exclusive (see Supplementary Figure S4). We leveraged this to classify all detected unique transcripts in terms of these splicing event classes. Incidence of internal events does not occur at the expected rate with respect to the terminal splicing class context, and as such are not entirely independent events. Perhaps most notable is that no exon skipping occurs in the absence of terminal splicing events, or in other words exon skipping only occurs in transcripts with an alternative transcription start site (TSS), an alternative 3’UTR, or both. Benjamini-Hochberg correction was applied across all comparisons to adjust for multiple-testing.

**Table 1.** Assessment of independence of internal splicing events with terminal events. Two-sided 2x2 Fisher’s Exact Tests were used to test transcripts in each terminal context against internal splicing context, with p-values corrected for multiple-testing using the Benjamini-Hochberg method. Alternative transcripts for this were taken from all comparisons to maximise the number of transcripts in which event occurrence could be examined.

| **Terminal event context** | **Internal event context** | **Observed** | **Expected** | **Observed/Expected** | **Log<sub>2</sub>((Observed/Expected) + 1)** | **Fisher’s Exact Test p-value** | **Adjusted p-value** |
|---|---|---|---|---|---|---|---|
| None | Alternative internal splice site choice | 96 | 58.3 | 1.646 | 1.404 | 2.47E-27 | 9.87E-27 |
| Alternative TSS | Alternative internal splice site choice | 18 | 31 | 0.581 | 0.661 | 6.62E-05 | 8.83E-05 |
| Alternative 3’UTR | Alternative internal splice site choice | 44 | 42.5 | 1.035 | 1.025 | 0.77980077 | 0.77980077 |
| Alternative TSS + Alternative 3’UTR | Alternative internal splice site choice | 23 | 49.2 | 0.467 | 0.553 | 5.78E-12 | 1.16E-11 |
| None | Skipped exon | 0 | 37.7 | 0 | 0 | 2.47E-27 | 9.87E-27 |
| Alternative TSS | Skipped exon | 33 | 20 | 1.648 | 1.405 | 6.62E-05 | 8.83E-05 |
| Alternative 3’UTR | Skipped exon | 26 | 27.5 | 0.946 | 0.961 | 0.77980077 | 0.77980077 |
| Alternative TSS + Alternative 3’UTR | Skipped exon | 58 | 31.8 | 1.824 | 1.498 | 5.78E-12 | 1.16E-11 |

## Discussion

As a first study applying long read transcriptome sequencing to fly ageing, we confirmed that ageing is associated with a loss of splicing fidelity. Furthermore our work suggests that DR affects splicing regulation, as we also found previously (Hayman & Simons 2026). Perhaps highlighting that splicing has strong autoregulation which may lead to striking ageing signatures, as we recently argued (Simons & Tatar 2026). Our work further shows enriched co-occurance of certain splicing events, for which we currently do not understand the mechanisms.

Our observation that splicing events are unique to context and appear unregulated compared to differential transcription is similar to recent findings on splicing in the brain of caloric restricted mice (Tye et al. 2026). Similarly in rhesus monkeys isoform expression in the ageing hippocampus was mainly sex-specific, again suggesting context-specificity (Harper-Alexander et al. 2026). These observations fit with the idea that splicing is a regulatory layer that is highly flexible and responsive to the environment, key to phenotypically plastic responses (Wright et al. 2022). When during ageing the regulatory mechanisms that organise splicing in response to context break-down a seemingly largely heterogenous response is apparent, as the machinery is engaged in phenotype-specific responses (Simons & Tatar 2026).

The observation of an increase of splicing events on average with ageing may thus be a symptom of the loss of the regulation of splicing and its associated wider molecular biology. It is possible that the widespread signature of splicing errors across disease and ageing (Tazi et al. 2009; Angarola & Anczuków 2021) is a consequence rather than necessarily a direct cause. However, there do appear to be disease-specific mechanisms which strongly suggest that splicing errors are directly responsible. For example, in TDP-43-related pathology, a strong link with splicing errors and disease pathology was recently demonstrated (van Zuiden et al. 2026). Whether more widely during ageing splicing errors contribute to the deleteriome (Gladyshev 2026) and in turn contribute to functional declines observed during ageing is difficult to directly establish.

Whether the splicing errors we report here and others have observed are sufficient to drive age-related functional decline and subsequently mortality is a quantitative scaling question (Yücel et al. 2026). The number of events we detect may be relatively small but could cause widespread effects. Additionally our estimate of how prevalent these effects are may be out by orders of magnitude due to sequencing depth limitations as well as the combination of different cells and tissues in one sample. High spatial and single-cell resolution can help to understand this question more clearly (Mincarelli et al. 2023), but cannot fully answer it. Either direct manipulation of splicing isoforms or indirectly manipulating the upstream machinery responsible for its regulation can test a causal relationship between ageing and splicing.

Recent developments in this area are growing, starting with work in *C. elegans* showing splicing factors are required for pro-longevity treatments, and their manipulation can independently extend lifespan (Heintz et al. 2017). We recently found that knockdown of *Rbp1*, which encodes a highly expressed SR protein, extends *Drosophila* lifespan (Hayman & Simons 2026), while a separate study in mice demonstrated that overexpression of the SR protein *SRSF1* improved healthspan and lifespan outcomes (Plesa et al. 2026).

Understanding how these treatments change the splicing landscape directly or if there are pleiotropic effects of these proteins that affect ageing (Hautbergue et al. 2017) will be an important area for research. Continued advances in sequencing techniques, such as long-read sequencing and improved transcriptome annotation, including bioinformatic pipelines, combined with in-depth studies on pro-longevity spliceosome component manipulations (Hayman & Simons 2026) can in future reveal the mechanisms underpinning these effects. Such studies may reveal ways to specifically target how splicing is regulated or minimise the production of specific harmful isoforms, which can ultimately be harnessed to achieve a healthier lifespan for all.

## Methods

### Fly strain and culture conditions

We used the *Drosophila melanogaster* ywR strain to understand splicing in relation to ageing and DR, as we previously found this strain showed consistent strong effects in terms of lifespan extension upon DR (Phillips & Simons 2024). Flies used for experiments were grown and kept at 25°C on “Rich” dietary conditions, as previously detailed (McCracken, Adams, et al. 2020; McCracken, Buckle, et al. 2020; Hayman et al. 2025), and upon eclosion were allowed to mate for 2 days, before being sorted by sex into longevity cages (Good & Tatar 2001). For consistency and to prioritise sample size over being able to estimate any sex effects, all flies in this study were female. Every 2 days fly food was refreshed, dead flies were scored and removed from each cage. The climate controlled room that we do our longevity experiments in, has humidity control at 60% humidity. Diets differed only in yeast content (2% for DR, 8% for fully fed (“Rich”) diets) with the following constant ingredients: 6% cornmeal, 13% table sugar, 1% agar, 0.225% nipagin (all w/v) (Gautrey et al. 2026).

### Experimental set up and sampling

Experimental cages contained between 76-101 female flies, with 5 cages per treatment (Rich or DR diets). Once every 4 days, 1 fly per cage was sampled and immediately snap frozen. Samples were processed as one fly per sample and were kept at −80°C until RNA isolation and library preparation. Samples eventually used for sequencing originated from 5 time points: age 6-9 days (“Young”, approximately 98% survival); age 32-41 days (“Old”, Rich only, approximately 15% survival); age 37-41 days (“Early midlife”, DR only, approximately 70% survival); age 65-69 days (“Late midlife”, DR only, approximately 38% survival); 73-74 days (“Old”, DR only, approximately 15% survival). See Supplementary Figure S1 for an illustration of where these sampling time points lie on the survival curves for each dietary condition. For each condition, 4 samples were obtained. To test for effect on survival, a proportional Cox hazard mixed-effects test was used (Therneau 2012), using a model to account for eclosion date and pseudoreplication between cages.

### RNA isolation, long-read sequencing and differential gene expression analysis

RNA was isolated from experimental samples using an RNeasy Mini Kit (QIAGEN) and concentration and quality assessed using a Qubit 3 (Thermo Fisher Scientific). The cDNA library for long-read sequencing was subsequently prepared using the manufacturer’s recommended protocol from a SQK-PCB111.24 cDNA-PCR Barcoding Kit and loaded onto a R9.4.1 flow cell on a PromethION 2 Integrated (all Oxford Nanopore Technologies). The median read length was 932 bp and the median number of reads per sample was 1.8 million.

Sequencing data from each sample were aligned to the *Drosophila melanogaster* BDGP6.32 reference genome with minimap2 in splice-aware mode (Li 2018), and a custom transcriptome was assembled and merged across samples using StringTie guided by the BDGP6.32 reference genome annotation (Pertea et al. 2015). Known and novel transcript isoforms in the custom transcriptome were classified and mapped to genes against the reference annotation using gffcompare (Pertea & Pertea 2020), and transcript-level isoform abundance was quantified by aligning reads to the custom transcriptome with minimap2 followed by Salmon (Patro et al. 2017). Transcript-level abundance estimates generated by Salmon were summarized to the gene level using tximport (Soneson et al. 2015) based on transcript-to-gene mappings from the custom transcriptome, retaining novel StringTie locus identifiers (“MSTRG”) where no gene annotation was present. Gene-level count matrices were imported into edgeR (Robinson et al. 2010) and normalized for library size using the trimmed mean of M-values method. Dispersions were estimated across all experimental groups (estimateDisp), and generalized linear models were fitted to test for differential expression using likelihood ratio tests across relevant comparisons.

### Differential transcript use and splicing classification analysis

DRIMSeq (Nowicka & Robinson 2016) and DEXseq (Anders et al. 2012) were used to assess differential transcript use for each gene, following a previously described workflow (Love et al. 2018), including stage-wise multiple-testing adjustment in stageR (Van den Berge et al. 2017). Significantly differentially used transcripts were structurally classified against the dominant reference isoform of their gene using coordinates extracted via GenomicFeatures (Lawrence et al. 2013). The classification logic used to annotate which alternative splicing event classes were present in each transcript is shown in Supplementary Figure S4.

In order to assess the independence of alternative internal splice site choice and exon skipping with occurrence of terminal events in our data, two-sided 2x2 Fisher’s Exact Tests were used to test transcripts in each terminal context against internal splicing context. Benjamini-Hochberg correction was applied across the comparisons to adjust for multiple-testing.

To compare genes differentially expressed with those with differential transcript usage (DTU) upon ageing or DR, the top 10% most upregulated or downregulated of genes by log_2_FC and DTU effect size were compared. Considering that a single gene may have multiple alternative transcripts shifting in potentially opposing directions, the DTU effect size and directionality for each gene was taken as that of the most strongly shifting transcript. For each comparison tested (Old vs Young (Rich), Old vs Young (DR) and DR vs Rich (Young)), a 2x2 two-sided Fisher’s Exact Test was used to compare whether the most upregulated genes by differential gene expression were also the most upregulated by DTU, and likewise for the most downregulated genes. Benjamini-Hochberg correction was used to apply multiple-testing correction.

Gene Ontology (GO) enrichment analyses were undertaken using the “weight01” algorithm in the TopGO R package (Adrian Alexa 2017). A minimum node size of 3, with at least 2 significant genes, was used to filter biologically relevant GO terms.

## Acknowledgements

We thank Emily Denham & Laura Hartshorne for technical support. DJH is a Vivensa Foundation Early Career Postdoctoral Fellow (ECRF24\13). MJPS was a Sir Henry Dale Fellow (Wellcome and Royal Society: 216405/Z/19/Z) that supported DJH and GA, in part. GA is currently supported by a NERC ACCE DTP PhD studentship (NE/S00713X/1).

## Supplementary data

**Supplementary Figure S1.**
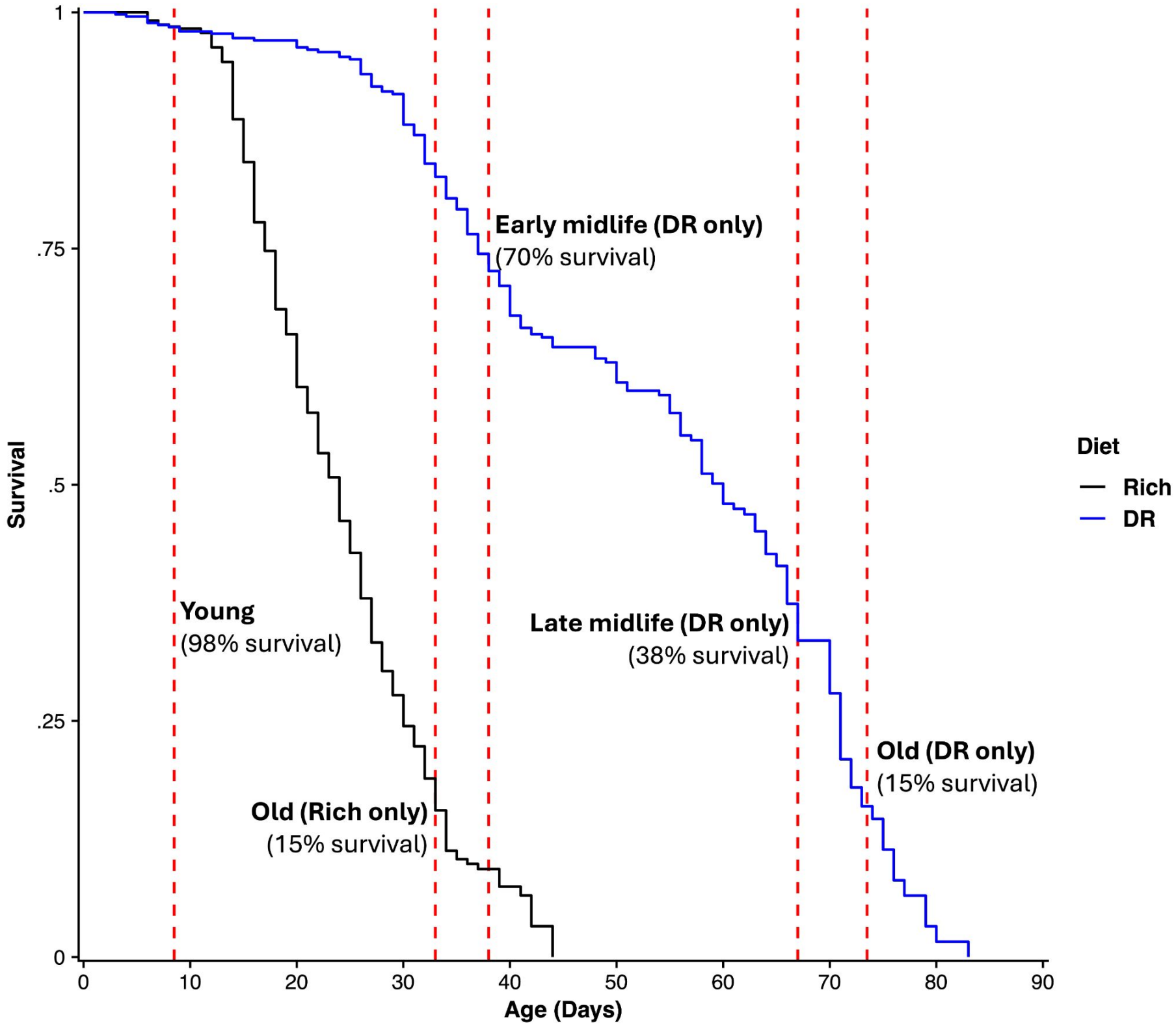
Survival curves and sampling timepoints. After eclosion, ywR *Drosophila melanogaster* flies were allowed to mate for 2-days, before females were sorted into 5 longevity cages per condition, with each cage containing 76-101 flies. As we and many others have previously observed, flies on a DR diet lived substantially longer than those fed a Rich diet. Cox mixed-effects model on effect of DR vs Rich: p-value < 0.0001, log_e_(Hazard ratio) = −2.24). Red dashed lines indicate the median points at which flies for each condition were sampled: age 6-9 days (“Young”, approximately 98% survival); age 32-41 days (“Old”, Rich only, approximately 15% survival); age 37-41 days (“Early midlife”, DR only, approximately 70% survival); age 65-69 days (“Late midlife”, DR only, approximately 38% survival); 73-74 days (“Old”, DR only, approximately 15% survival).

**Supplementary Figure S2.**
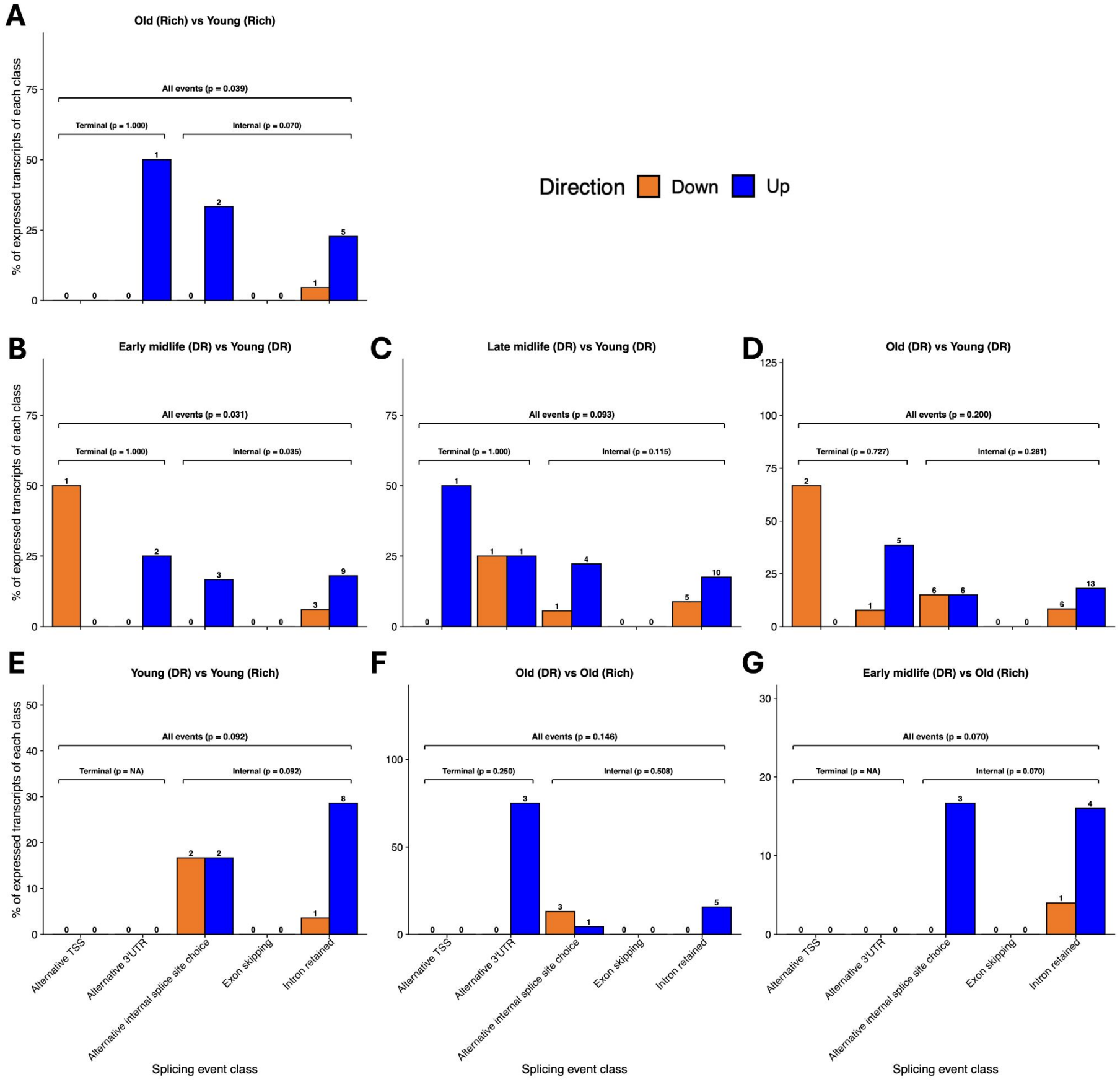
Sensitivity analysis of data presented in Figure 1, excluding all transcripts that contain multiple events. Most significant DTUs are filtered out when selecting for transcripts harbouring only a single alternative splicing event class. As in Figure 1, two-sided exact binomial test p-values are shown, comparing the proportion of transcripts significantly shifting up vs down overall (top bracket), or split into terminal and internal event classes (bottom brackets), against a null expectation of equal directional split. Although much statistical power is lost due to the reduced number of significant DTUs, a clear shift towards increased use of alternative transcripts can be observed, which is similar to Figure 1.

**Supplementary Figure S3.**
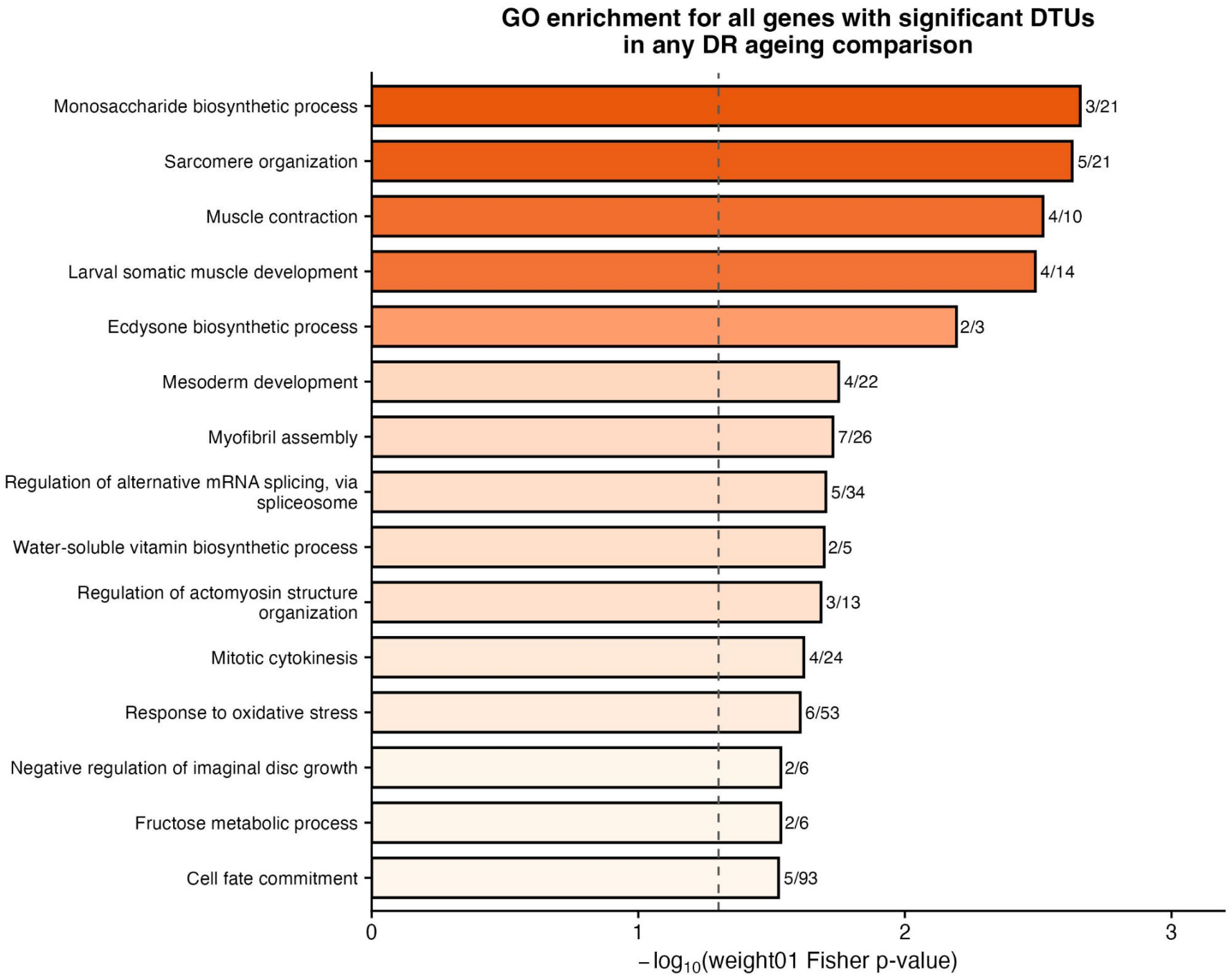
Top 15 most enriched Gene Ontology (GO) terms for genes with significant differential transcript usage (DTU) during ageing under DR. The most enriched categories each contain few significantly DTU genes, illustrated as the numbers alongside each bar; the numerator is the number of significant genes, whereas the denominator is the total number of genes in that category in the tested universe for enrichment. For this analysis, the background universe was all genes tested for DTU in any of the DR ageing comparisons. Enrichment was tested using the ‘weight01’ algorithm in the TopGO R package, with a minimum node size of 3, each containing a minimum of 2 genes with significant DTU.

**Supplementary Figure S4.**
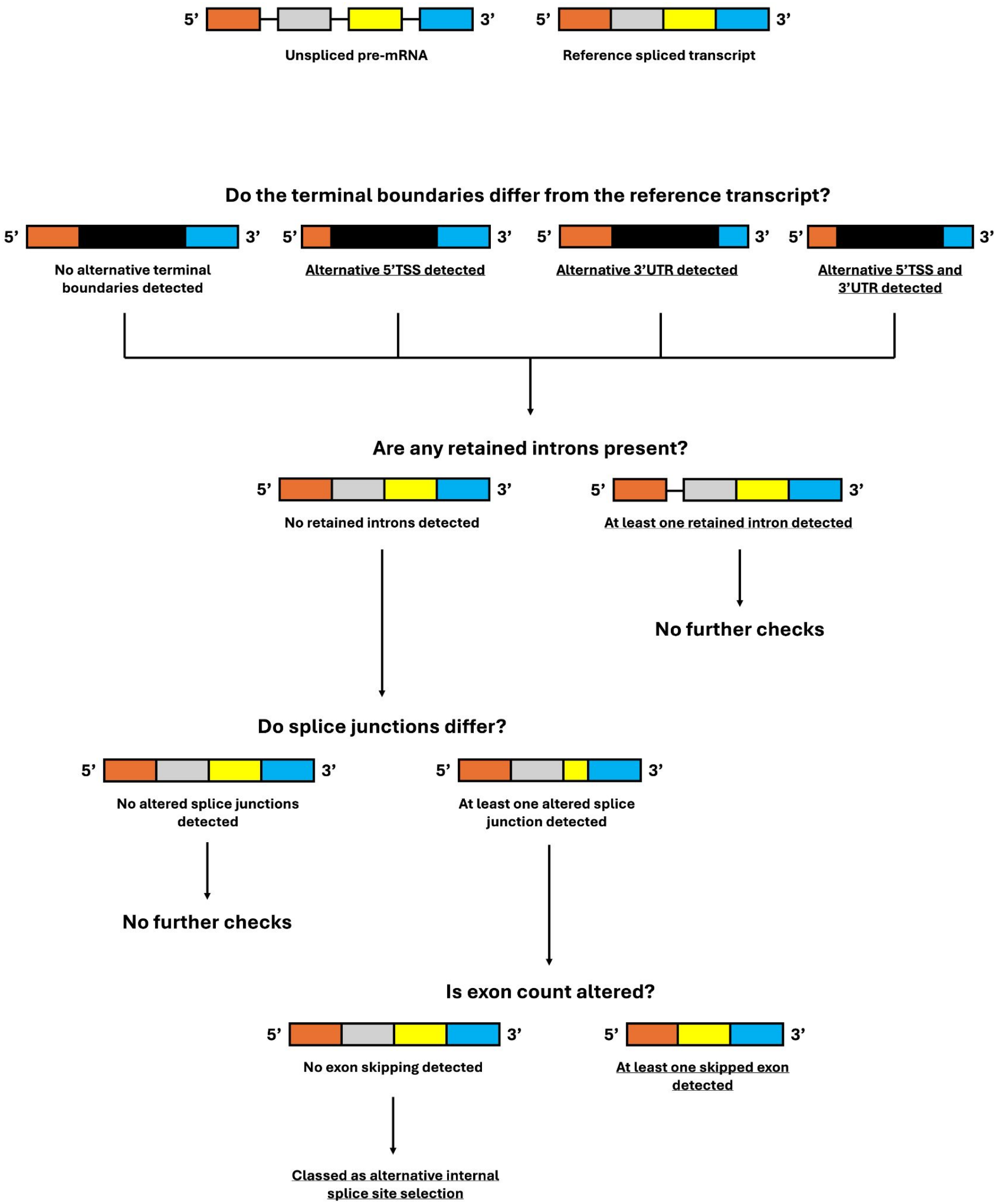
Classification logic used to annotate alternative splicing event classes for each expressed alternative transcript. Note that using our methodology, detection of internal events are mutually exclusive from one another. However, terminal boundary events are not mutually exclusive to one another in our pipeline and can additionally be detected in the same transcripts as those harboring internal splicing events. Underlined text indicates points at which a transcript is classified as having a particular class of alternative splicing event.

